# ALON: Abundance-based latitudinal distribution assignment, applied to global ocean metagenomes

**DOI:** 10.64898/2026.12.09.772553

**Authors:** Alyzza M. Calayag, Matthias Wietz, David M. Needham

## Abstract

Understanding the biogeography of marine taxa is key to resolving the drivers of diversity and ecosystem function, and provides a baseline to predict microbial responses to climate change. However, for planktonic microbes, defining biogeographic patterns is challenging because of dispersal, water mass mixing, and sparsity of data. Molecular datasets are growing, but currently there is no robust, systematic approach to delineate the latitudinal ranges of microbial taxa. Here, we developed ALON (Abundance-based Latitudinal distributiON), an R-based workflow based on empirical per-latitude abundances. ALON uses generalized additive models (GAMs) to partition the distribution of taxa into latitudinal ‘bins’ through abundance-based peak detection, identifying exclusive or preferential ranges, and accounting for factors such as filter size-fraction, bi-hemispherical distributions, and low or sporadic observations outside peak areas. Applying ALON to relative abundances of prokaryotes and eukaryotes from 4,791 metagenomic global ocean epipelagic samples assigned latitudinal bins to 36.6% (n=24,089) and 1.5% (n=70) of OTUs, respectively. ALON captured the well-known high-latitude prevalence of *Micromonas* and the tropical predominance of *Prochlorococcus*, and identified novel patterns such as bi-hemispherical high-latitude distributions of SAR92 (HTCC2207) and chlorophyte *Chloropicon mariensis* predominance in the tropics. ALON also highlighted high degrees of variation within taxa, for example *Pelagibacter*. Overall, of 673 prokaryotic OTUs with peaks in both polar zones (≥60° N/S), only 42 were detected there exclusively, whereas 473 of 1,480 OTUs were exclusive to high latitudes (≥45° N/S), showing that estimates of bipolarity depend strongly on how it is defined. ALON provides a systematic framework that can support, e.g., comparative studies of tropical vs polar taxa regarding genetic diversity and adaptations, as well as for trait- and species-area calculations.

## INTRODUCTION

Biogeography, studying the distribution and drivers of biodiversity, is fundamental to understanding adaptation, speciation, migration, and niches of taxa. In contrast to higher plants and animals, the global biogeography of microorganisms has only received attention in recent decades, largely enabled through advances in molecular, high-throughput sequencing and bioinformatic methods (Chu et al., 2020; Green & Bohannan, 2006; Martiny et al., 2006).

Global oceanic surveys provided substantial insight into the drivers of marine microbial diversity, such as temperature and depth, and how they impact global biogeochemistry and biogeography (Delmont et al., 2018; Guidi et al., 2016; McNichol et al., 2025; Sánchez et al., 2024; Sul et al., 2013; Sunagawa et al., 2015; Ustick et al., 2021). Although the distribution of microbial taxa across oceanic regions has been widely studied in recent decades (Amend et al., 2013; Brown et al., 2012; Galand et al., 2010; Ghiglione et al., 2012; Haggerty et al., 2017; Hagström et al., 2000; Latorre et al., 2026; Pierella Karlusich et al., 2025; Sommeria-Klein et al., 2021; Sul et al., 2013; Wolf et al., 2015; Wu et al., 2020), many studies remained qualitative when it comes to describing the distributions of individual taxa, challenging comparisons across taxa and regions. The quantitative assessment of latitudinal distributions in the ocean is challenging due to a variety of factors, including the sparsity of samples (Sarmento et al., 2025), high species diversity (Eguíluz et al., 2019), different sampling techniques (Pascoal et al., 2023), and the complex and dynamic structure of the water column (Richter et al., 2022). This necessitates robust frameworks to assign latitudinal distributions of marine microbes across environmental gradients.

To facilitate the systematic classification of the latitudinal distributions of taxa at global scales, we developed ALON (Abundance-based Latitudinal distributiON), a workflow that accounts for the complexity and sparsity of marine microbial-omic data. ALON employs generalized additive models (GAMs) to robustly partition microbial taxa in latitudinal bins by fitting smooth relationships between latitude and empirical relative abundances. By integrating GAM predictions and empirical data, ALON resolves whether taxa are restricted to, or enriched at, particular latitudinal zones. We applied ALON to 4,791 metagenomes from the global ocean and report the resulting classifications, with examples for selected prokaryotic and eukaryotic taxa.

## MATERIALS AND METHODS

ALON is an R-based workflow for characterizing the biogeographic distribution of microbial taxa. The workflow (available on GitHub: https://github.com/alyzzabc/ALON) consists of two main stages (Fig. 1A). The first stage, fit_GAM.R models abundances of each taxon across latitudes using generalized additive models (GAMs). The second stage, run_ALON.R designates latitudinal biogeographic categories based on the fitted abundance profiles. fit_GAM.R can be executed locally or on a high-performance computing system. The input is a sample-level table linking taxon identifiers and abundance estimates to the corresponding latitude. The dataset is first screened for the minimum number of positive detections for a given taxon across the full dataset. The unique taxon IDs that pass the screening are then divided into chunks and run sequentially or in parallel. Subsequently, run_ALON.R is run locally, implemented as a wrapper calling three internal modules to detect abundance peaks and classify bi- and mono-hemispherical taxa. When multiple inputs (for instance corresponding to multiple size fractions) are provided, a fourth module is automatically executed to reconcile classifications across inputs. Here, we demonstrate ALON for prokaryotic and eukaryotic taxa in the epipelagic zone (<200 m) from 4,791 global marine metagenomes.

**Figure 1.**
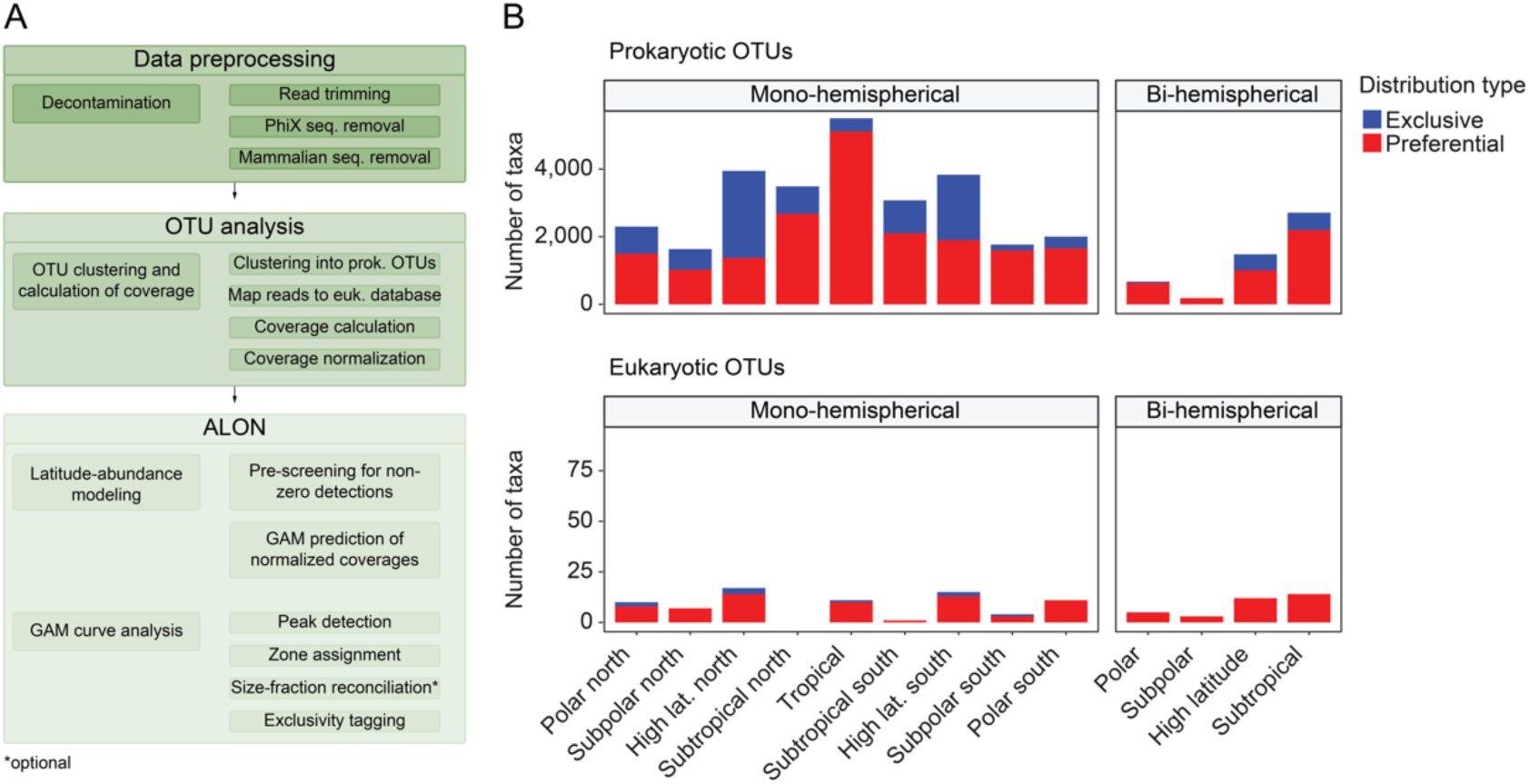
(A) Overview of ALON to assign latitudinal distributions. Prokaryotes were initially screened for at least five non-zero detections, whereas eukaryotes required at least one detection to maximize coverage. Size-fraction reconciliation is optional and is triggered only when multiple size fractions are provided. (B) Counts of OTUs per distribution and exclusivity for prokaryotes and eukaryotes. High latitude north/south bars include the OTUs of that hemisphere’s polar and subpolar bars, as do the bi-hemispherical high-latitude bars include polar and subpolar, respectively.

### Data pre-processing

Prior to running ALON, users need to process their sequence (or other input) data to generate a sample-level taxon abundance table. For this paper, we used metagenomic data from ocean circumnavigations and time-series experiments including Tara Oceans, BIO-GO-SHIP, Malaspina, and SPOT, among others (Acinas et al., 2021; Boulton et al., 2025; Gregory et al., 2019; Ignacio-Espinoza et al., 2020; Larkin et al., 2021; Mende et al., 2017; Nishimura & Yoshizawa, 2022; Roux et al., 2016; Sunagawa et al., 2015) (Supplementary Data 1). We first trimmed short reads using trimmomatic (Bolger et al., 2014) and decontaminated them by removing PhiX and mammalian sequences with bbmap (Bushnell, 2016). We used SingleM v0.19.0 (Woodcroft et al., 2026) based on the small ribosomal protein S19 (*rpsS*) and CORRAL v3.11.5 (Bazant et al., 2023) to identify prokaryotic and eukaryotic OTUs respectively. Both tools use a marker-based approach and compute the coverage of each taxon per sample, however SingleM partitions reads to taxa via *de novo* OTU generation followed by taxonomic assignment via phylogenetic placement, while CORRAL maps reads via bowtie2 (Langmead & Salzberg, 2012) to reference genes from the EukDetect v1 database (Lind & Pollard, 2021). Taxon names assigned by CORRAL were retained as distinct eukaryotic OTUs. OTUs with multiple taxonomic assignments that could not be resolved to genus level were grouped as “Other”. Thus, while these are conceptually different, each can be used with ALON and we refer to them each as OTUs. To generate taxon-abundance estimates, coverages for each taxon were normalized by dividing them by the total gigabase pairs (Gbp) per sample.

### Latitude-abundance modeling

For prokaryotes, we fitted latitudinal abundance curves for all OTUs retained after filtering for at least five positive detections (i.e., normalized coverage > 0). For eukaryotes, all OTUs with at least one positive detection were retained. These thresholds correspond to the min_detections parameter in ALON and can be flexibly adjusted. Latitudinal abundance distributions were then fitted using generalized additive models (GAMs) based on the normalized coverage of each taxon. Non-detections were included as zero coverage.

To reduce the influence of extreme values, positive coverage (non-zero) values of each taxon were used to determine the 99.5th percentile, and coverage values were capped at this threshold before transformation using log1p. GAMs were fitted using the *mgcv* R package (v1.9.1) with *k* = 12, gamma = 1, and smoothness parameters estimated by restricted maximum likelihood (REML). Models were fitted directly to sample-level observations without latitudinal binning, using a single smooth function across the observed latitude range. The use of sample-level observations preserves the original sampling resolution, while *k* = 12 provides sufficient flexibility to capture broad-scale latitudinal structure without requiring a highly complex smooth. These settings were used as the standard configuration in the present analyses, but can be adjusted to accommodate different datasets.

The fitted GAM for each OTU was evaluated from -90° to 90° at 1° intervals. Approximate 95% confidence intervals for the fitted curve were calculated as the fitted value ± 1.96 standard error on the log1p-transformed scale and back-transformed to the original coverage scale using expm1.

### GAM curve analysis

Each GAM-fitted curve was first split into three broad latitudinal zones (15–90°S, 15°S–15°N, 15–90°N) and screened for candidate peaks. Peaks were retained if (1) the GAM-predicted normalized coverage was ≥0.005 and (2) they were supported by at least two positive detections in the original sample data (normalized coverage > 0) within ±5° of the peak latitude. Where multiple peaks occurred within the same latitudinal zone, only peaks reaching at least 50% of the height of the tallest peak in that zone were retained. Requiring empirical support prevented retaining unsupported peaks arising solely from extrapolation of the GAM beyond the observed sampling range. For each zone, retained peaks were ranked by height, and those within 5° of one another were merged, keeping the tallest peak.

From this set of distinct retained peaks, the single tallest peak (i.e., maximum GAM-fitted normalized coverage) within each broad latitudinal zone was then selected to summarize the broad shape of the taxon’s distribution for biogeographic classification. Taxa whose selected peak or peaks occurred within 15°S–15°N were classified as tropical. The non-tropical zones were further subdivided into configurable cutoffs. Here, we used 15–45°N/S for subtropical, 45–60°N/S for subpolar, and ≥60°N/S for polar zones. Taxa with selected peaks in corresponding bands of both hemispheres were assigned bi-hemispherical categories; for example, taxa with peaks in both polar zones were classified as bipolar. A broader "bi-hemispherical high-latitude" category was also defined using the lower boundary of the subpolar zone (45°). This category includes taxa whose tallest peaks lie at ≥45° in both hemispheres, including cases where the two peaks fall into different high-latitude bands (e.g., a northern peak at 61°N and a southern peak at 47°S). Bipolar and bi-subpolar taxa therefore also fall within this broader category. Asymmetric bi-hemispherical distributions outside this high-latitude category, such as a subtropical peak in one hemisphere and a subpolar peak in the other, were not assigned a bi-hemispherical category. Taxa that did not meet bi-hemispherical criteria were subsequently evaluated for mono-hemispherical distributions and classified according to the latitudinal band containing their tallest retained peak.

### Reconciliation of size fraction results

ALON can integrate biogeographic classifications obtained from up to three user-defined input datasets. For instance, as in our example dataset, this can be different size fractions of filtered seawater. The user specifies these datasets directly, and ALON reconciles the resulting classifications. When two input datasets are used, a latitudinal classification is retained when both datasets agree or when one has a classification, but not when they disagree. When three datasets are used, a classification is retained if two datasets agree and a third is unclassified or disagrees.

In this study, prokaryotic distributions were fitted separately using (1) all size fractions combined (<0.2 μm, 0.2–5 μm, >0.2 μm, and >0.8 μm) and (2) the 0.2–5 μm and >0.2 µm fractions combined. When both analyses yielded the same classification, that classification was retained; if only one analysis produced a classification, that result was retained; and conflicting classifications were not considered. For eukaryotes, latitudinal distributions were inferred from all size fractions combined to maximize coverage.

Following integration of size fraction results, taxa with an assigned latitudinal distribution were tagged as either ‘exclusive’ or ‘preferential’. Exclusivity was assessed using the most comprehensive available dataset; for example, when both all-fraction and cellular-fraction inputs were available, the all-fraction dataset was used. A taxon was tagged as exclusive if all positive detections (normalized coverage >0) occurred within the latitudinal range corresponding to its assigned distribution, and as preferential if positive detections also occurred outside that range. For example, a taxon with its tallest peaks at 65°N and at 62°S and with no detections outside the polar bands was classified as “exclusive bipolar.” Cosmopolitan OTUs were defined by at least two non-zero coverage values within at least six out of seven latitudinal bands.

## RESULTS

### Description of input dataset

We applied ALON to marine metagenomes from 4,791 global samples comprising short (n = 4,715) and long (n = 76) read metagenomes (Supplementary Data 1). SingleM produced 546,560 prokaryotic OTUs and CORRAL produced 5,041 eukaryotic OTUs. Normalized coverage across samples was calculated per OTU by dividing its coverage by the Gbp per sample. We retained prokaryotic OTUs detected at least five times (retaining 65,750) and eukaryotic OTUs detected at least once (retaining 4,587). These thresholds represent only the initial screening step and determine which OTUs are passed to the GAM-fitting stage.

### Modelling and assignment of latitudinal distributions

We then used generalized additive models (GAMs) on the normalized coverages to derive per-latitude relative abundance estimates for each OTU, followed by assignment to seven latitudinal zones: polar (≥60° N/S), subpolar (45°–60° N/S), subtropical (15°–45° N/S), and tropical (15°S–15°N). North and south high-latitude (≥|45°|) bands were also used which encompass both polar and subpolar zones. Peaks were retained only if their fitted normalized coverage exceeded 0.005 and at least two positive detections supported them within ±5° of the peak latitude. OTUs were first delineated into bi-hemispherical (peaking in corresponding northerly/southerly zones) or mono-hemispherical (only one peak). OTUs were then further categorized into exclusive (GAM peak/s and all sample detections in the same zone/s) and preferential (may occur, but in relatively lower abundance, outside of their latitudinal peak/s). Overall, ALON classified the latitudinal distributions of 24,089 (36.6%) prokaryotic and 70 (1.5%) eukaryotic OTUs (Fig. 1B).

Among the 24,089 prokaryotic OTUs, tropical distribution was the most common, followed by high-latitude north and high-latitude south (Fig. 1B). About 80% of the prokaryotic OTUs showed a preferential distribution. In the high-latitude north, however, exclusive OTUs outnumbered preferential OTUs by approximately two-fold, and their fractions were almost equal in the high-latitude south (Fig. 1B). Among the 70 eukaryotic OTUs for which an assignment was possible, high-latitude north (n = 17) and south (n = 15) were the most common, while 11 OTUs were assigned a tropical distribution. Similar to the prokaryotic OTUs, there were more preferential eukaryotic OTUs than exclusive ones.

ALON also identified taxa with bi-hemispherical distributions. In particular, among the bi-hemispherical taxa, those found in each sub-tropical region were most common (n=2,710 for prokaryotes and n=14 for eukaryotes), followed by those in high-latitude (n=1,480 for prokaryotes and n=12 for eukaryotes), and polar regions (n=673 for prokaryotes and n=5 for eukaryotes) (Fig. 1B). Strictly bipolar OTUs were rare: of the 673 bipolar prokaryotes, only 6% were exclusive to polar zones, whereas 32% of bi-hemispherical high-latitude OTUs were exclusive to ≥45° (Fig. 1B). We additionally identified 956 and 92 prokaryotic and eukaryotic cosmopolitan OTUs (i.e., at least two non-zero coverage values within at least six out of seven latitudinal bands). The low number of cosmopolitan prokaryotes is consistent with their reported high degree of endemism (Pommier et al., 2007; Ruiz-González et al., 2019). However, for eukaryotes the trend was the opposite, with a fewer number of eukaryotes that received latitudinal classifications, relative to those classified as cosmopolitan. This may be a consequence of overall reduced detection of eukaryotes relative to prokaryotes resulting in rare or regionally restricted taxa, being consistently under-detected or detected at low abundance challenging the ability to model their abundances robustly.

### Taxonomy of regional and bi-hemispherical lineages

Among prokaryotic OTUs with genus-level taxonomic assignments, *Pelagibacter* consistently dominated in terms of relative abundance within the sub-tropical and high-latitude distribution categories (Fig. 2A, 3A), reflecting its global numerical dominance (Morris et al., 2002) and the large number of ecotypes (Kraemer et al., 2020; Vergin et al., 2013). Additionally, *Pelagibacter* OTUs were also assigned across all categories, illustrating distributional variation of OTUs within this genus. Meanwhile, *Prochlorococcus* OTUs were most relatively abundant within the tropics (Fig. 2a, Fig. 3B), consistent with its key role as marine photoautotrophs in lower latitudes (Flombaum et al., 2013). To illustrate ALON’s characterization of taxon distributions, we examined the abundance of the most abundant *Pelagibacter* OTU (Fig. 3A), which shows preferential high-latitude distribution and is found in almost every sample >|60°| (Fig. 3A), and additionally a *Prochlorococcus* OTU that is preferentially found in the tropics (Fig. 3B). These OTUs highlight the challenge in assigning binary cutoffs as the *Pelagibacter* OTU detected below 45° N/S and the *Prochlorococcus* OTU outside the tropics (15°S–15°N), respectively, resulting in their preferential designation. In addition to these well-studied patterns, ALON identified less reported biogeographic patterns. Several lineages of *Gammaproteobacteria* HTCC2207 (SAR92), D2472 (SAR86), SCGC−AAA076−P13 (SAR86) and Flavobacteria ASP10−02a OTUs showed bi-hemispherical high-latitudinal distributions.

**Figure 2.**
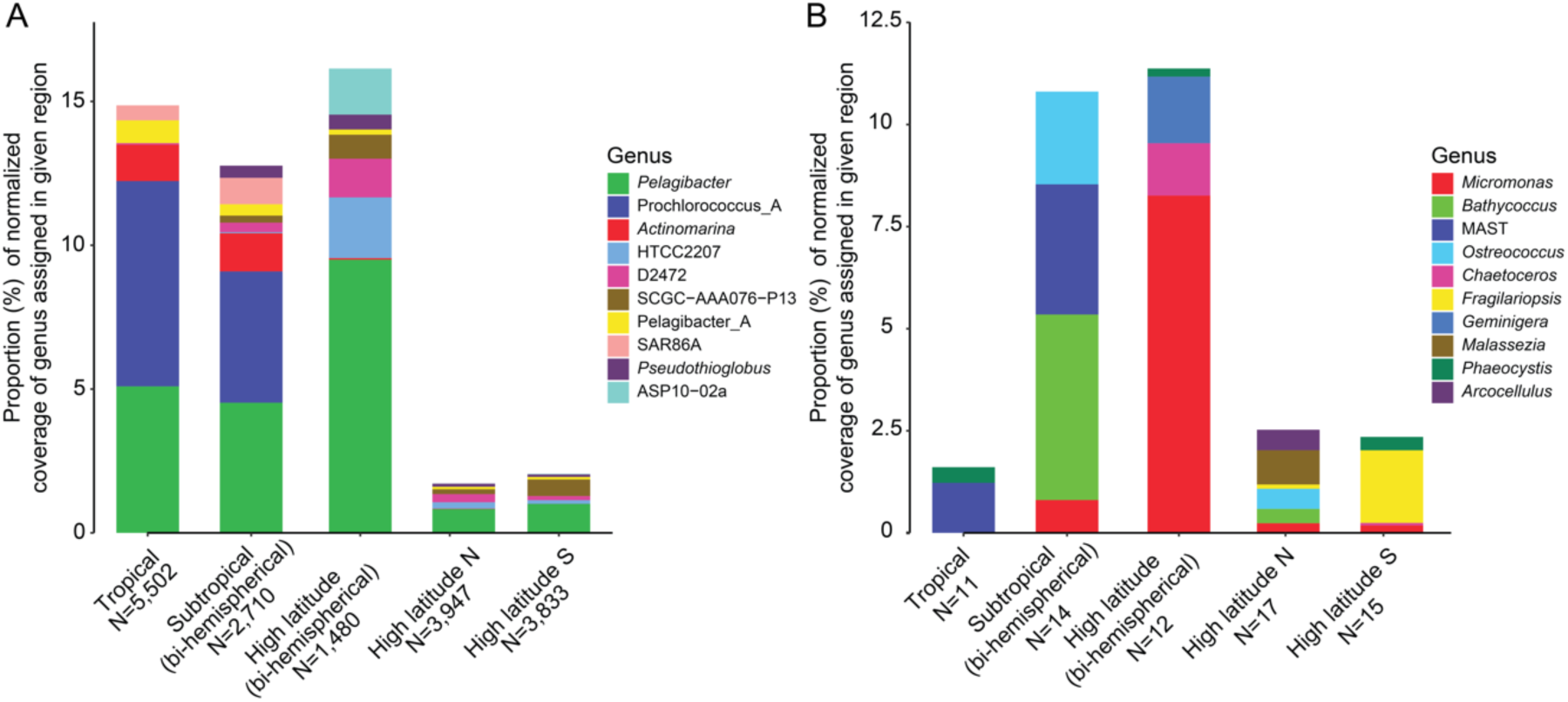
The ten genera with the highest summed normalized coverage across the various latitudinal distributions shown for (A) prokaryotes and (B) eukaryotes. Summed normalized coverage of OTUs per genus and assigned to the corresponding latitudinal distribution category is expressed as a percentage of the total normalized microbial coverage within the respective sampling region, e.g. tropical-assigned *Pelagibacter* OTUs account for 5% of prokaryotic coverage in the tropical zone. Total number of OTUs assigned for each latitudinal distribution category is indicated.

**Figure 3.**
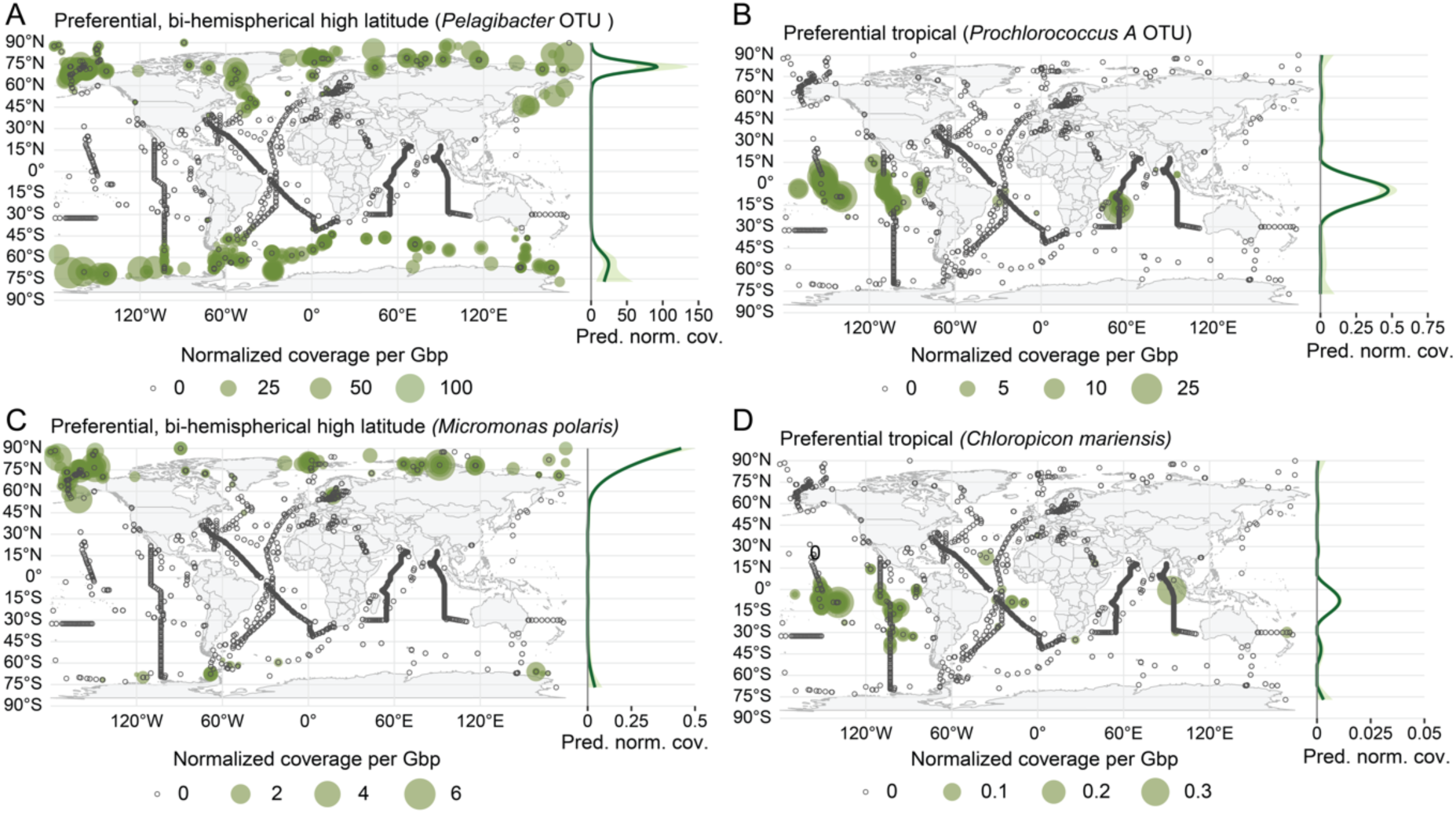
Global distribution of representative OTUs alongside GAM-predicted abundances for (A) a preferential bi-hemispherical high-latitude *Pelagibacter* OTU; (B) preferential tropical *Prochlorococcus* clade A OTU; (C) a preferential bi-hemispherical high-latitude *Micromonas polaris*; and (D) preferential tropical *Chloropicon mariensis*. GAM curves are shown with approximate 95% confidence interval bands around the fitted values. Because sampling extended only to approximately 77°S, displayed GAM curves were truncated accordingly for visualization. Note that each plot is scaled independently.

Likewise, eukaryotic OTUs showed considerable taxonomic distinctions across latitudinal bins. *Micromonas* is a prominent high-latitude taxon, with greatest relative contribution in the bi-hemispherical high-latitude category (Fig. 2B, 3C). This bi-hemispherical high-latitude distribution supports earlier studies from the Arctic (Bachy et al., 2022; Freyria et al., 2021; Lovejoy et al., 2007) and the Southern Ocean (Hamilton et al., 2021; Kaushik et al., 2025; Simmons et al., 2015). Meanwhile *Bathycoccus*, *Ostreococcus*, and MAST OTUs were the most prevalent taxa assigned to the subtropical regions. Northern high latitude OTUs were also enriched in *Bathycoccus* and *Ostreococcus* OTUs, but also *Arcocellulus*, while southern high latitude OTUs were characterized primarily by *Fragilariopsis* and *Phaeocystis*. These observations are consistent with greater importance of prasinophytes in northern high latitudes compared to diatoms and *Phaeocystis* in the Southern Ocean (Arrigo et al., 1999; Wolf et al., 2015). As an illustrative eukaryotic example of a tropical taxon, ALON identified a preferentially tropical distribution of *Chloropicon mariensis* (a photosynthetic picoeukaryote within *Chloropicophyceae*), peaking at around 7.5° S (Fig. 3D). These observations support the isolation source and molecular surveys of *Chloropicon,* where detections have come from relatively low latitudes (Lin et al., 2022; Lopes Dos Santos et al., 2017).

## DISCUSSION

Microbes, despite their small size and high dispersal potential, exhibit local and regional differentiation (Eriksson et al., 2026; Ghiglione et al., 2012; Sommeria-Klein et al., 2021; Wietz et al., 2010). Studies on marine microbial biogeography have advanced our understanding of, for example, endemicity of polar taxa (Ghiglione et al., 2012; Shiozaki et al., 2023). Despite the fundamental importance of biogeographic knowledge for understanding ecosystem structuring and function, no statistical framework exists, to our knowledge, to partition microbial taxa into latitudinal bins, reliably assigning delineation into groups ‘bipolar’ and ‘tropical’, which would be useful for studies focusing on adaptation, genetic diversity, and connectivity within the ocean.

To address this gap, ALON classifies the latitudinal distribution of individual microbial taxa and while considering various complexities of oceanic microbial community in mind, such as sparsity of sampling, high degrees of variation in recovery of taxa, and different sampling strategies (e.g., size fractionation). ALON classifies observed latitudinal abundance patterns via GAMs with empirical checks built-in, so classifications are not driven by extrapolation into unsampled latitudes. The workflow is flexible, where users can define the latitudinal thresholds, as needed. ALON further reconciles biogeographic assignments across fractions using predefined consistency rules, providing an additional check for the robustness of the final classification.

ALON’s classifications are only as good as the input data. Rare or sparsely-detected microbes are difficult to classify, whereas densely sampled regions as well as seasonal variation (Raes et al., 2024; Sandaa et al., 2018; Ward et al., 2017; Wietz et al., 2021) may introduce bias. These aspects need consideration when comparing across datasets with different sampling designs and seasons. The eukaryotic data gives a clear illustration of these limitations where sequencing strategy and depth (Krinos et al., 2024), together with lower cell numbers (Caron et al., 2017), are likely causes for the low recovery and classification of eukaryotic OTUs. Furthermore, bioinformatic preprocessing plays a role, which in our example fundamentally varies for prokaryotes vs eukaryotes. SingleM generates novel OTUs followed by phylogenetic classification of reads, while CORRAL depends on high-stringency sequence matching to known sequences, potentially masking finer-scale regional patterns at sub-species level. Although we focused on metagenomics-derived abundances, ALON could be similarly applied to distributional patterns of functional genes (Haggerty et al., 2017), viral populations (Gregory et al., 2019), or rRNA amplicon datasets (McNichol et al., 2025) which might be particularly valuable for the eukaryotic communities undersampled in the present study.

Overall, we acknowledge that the reported latitudinal patterns are influenced by a variety of other physico-chemical and oceanographic parameters plus effects by pelagic vs. coastal sample origin. Because ALON does not consider physico-chemical parameters and microbial dispersal, it cannot distinguish environmental filtering from dispersal limitation. Ocean circulation, in particular, contributes to microbial distribution (Raes et al., 2018; Richter et al., 2022) which is not resolved here because ALON pools across basins. The future integration of environmental context could help disentangle the individual and combined effects of environment and dispersal. ALON classifications should therefore be interpreted as latitudinal preferences with likely multiple additional drivers. Additionally, we focused here on the epipelagic (< 200 m) considering the greater sparsity of deep-water samples (approximately five-fold less sampled, Supplementary Data 1) combined with relatively weaker biogeographical gradients in deep vs. surface waters between the poles (Ghiglione et al., 2012). This represents an interesting avenue of future research as the deep ocean connects disparate regions through global water mass circulation.

Despite these limitations, ALON facilitates resolving large-scale biogeographic patterns at the scale of tens of thousands of individual taxa. ALON uses explicit, reproducible and flexible (user-definable) criteria for latitudinal categories, via a modular workflow with two stages that run independently. The GAM-fitting stage is also configurable through consistent and systematic definitions, allowing the user to adjust smoothing-related parameters as well as latitudinal cutoffs for model fitting and curve evaluation to accommodate different datasets or research objectives. Together, ALON promotes advancement of the understanding of marine microbial biogeography and sets the stage for novel insights into adaptation, genetic diversity, and connectivity of taxa in the global ocean.

## AUTHOR CONTRIBUTIONS

AMC and DMN conceived the project. AMC designed and implemented the R workflow, with supervision and guidance by DMN. AMC wrote the first draft of the manuscript, revised and edited by MW and DMN. All authors approved the final version.

## ACKNOWLEDGEMENTS

The authors gratefully acknowledge the large number of contributors of the public sequencing and environmental data that went into this application of ALON. The authors acknowledge the NESH high-performance computing system of Christian-Albrechts-Universität zu Kiel (CAU).

## DATA AND CODE AVAILABILITY

The workflow and code to reproduce figures are available on GitHub: https://github.com/alyzzabc/ALON. Latitudinal assignments and input tables are TBD (available upon request/publication).

